# High-fidelity model of visually-evoked responses reveals differences in multi-feature encoding between major primate retinal ganglion cell types

**DOI:** 10.64898/2026.12.10.773052

**Authors:** Saad Idrees, Bella Hofflich, Alexandra Kling, Alexander Sher, Alan Litke, E.J. Chichilnisky, Joel Zylberberg

## Abstract

The classical notion of a receptive field summarizes sensory encoding as a single feature that a neuron extracts from its input. But nonlinearities in neural response, such as subunit pooling, imply that a neuron can instead encode multiple features, and the sensitivity to those features can change with context. Two important aspects in which multi-feature encoding can vary are feature dimensionality (the number of independent features encoded), and feature context-dependence (the degree to which the sensitivity to those features varies with context). Here, we investigate multi-feature encoding in distinct neural populations by leveraging a high-fidelity computational model of the output of major ganglion cell types in the primate retina. The model captures ∼90% of the explainable variance in visually-evoked responses, revealing multi-feature visual encoding more fully than is possible with previous models. Using the model, we determined that the major primate retinal ganglion cell types feeding the magnocellular and parvocellular visual pathways differ in both feature dimensionality and context-dependence. These differences suggest that they contribute to natural vision in distinct ways that were not previously appreciated.

## Introduction

A sensory neuron is classically characterized by what it responds to, typically using a receptive field or tuning curve (Vilankar and Field 2017; Kuffler 1953; Hubel and Wiesel 1962; Sharpee 2013; Dayan and Abbott 2005). These measurements capture a neuron’s sensory function with a static description (Sharpee 2013; Wienbar and Schwartz 2018). However, neural circuits often contain subunit elements that are combined nonlinearly to drive the output of a neuron (Hochstein and Shapley 1976; Turner and Rieke 2016; Poirazi et al. 2003; London and Häusser 2005; Euler et al. 2002; Major et al. 2013; Schwartz and Rieke 2011). These subunits can differ in the stimulus features that they encode (London and Häusser 2005) causing the neurons to be sensitive to multiple independent stimulus features, and potentially different features under different contexts (Rivlin-Etzion et al. 2012; Deny et al. 2017; Goldin et al. 2022; Sharpee 2013; Liu and Gollisch 2015; Ahn et al. 2020; Fairhall et al. 2006; Sincich et al. 2009; Fitzgerald et al. 2011). Two important aspects in which multi-feature encoding can vary are feature dimensionality, the number of features a neuron encodes, and feature context-dependence, the degree to which sensitivity to those features change with the stimulus. Although approaches exist to characterize multi-feature encoding, it remains an open question whether these properties are consistent across sensory neurons or vary systematically across cell types. This gap prevents us from understanding whether and how differences in multi-feature encoding might reflect the distinct roles different cell types play in perception and behavior.

The retina provides an opportunity to answer this question in a well-defined neural circuit, where the four retinal ganglion cell types that dominate vision in primates - ON and OFF parasol and midget cells (Dacey 2004) - transmit parallel streams of visual information from the eye to the brain through the magnocellular and parvocellular pathways. Although the different response characteristics in these cell classes have long been appreciated based on simple stimuli and/or linear characterizations (Manookin and Rieke 2026; Kling et al. 2024; Field and Chichilnisky 2007; Bernstein and Puthussery 2026), no previous work has fully captured their nonlinear responses or characterized the differences in the visual signals they carry over a wide range of conditions. Thus, the differences in the feature sensitivity of the main visual pathways in primates remain unclear.

We investigated how multi-feature encoding differs between the dominant primate RGC types by characterizing their feature dimensionality and feature context-dependence. To summarize each cell’s feature encoding across a wide range of stimuli, a computational model employing a convolutional neural network (CNN) was developed to predict the visually evoked responses of macaque ON parasol, ON midget, OFF parasol and OFF midget RGCs recorded with a high-density multielectrode array. Because the reliability of these inferences depends crucially on model accuracy, both data curation and model architecture were optimized for predictive accuracy (see Methods). The resulting model explained approximately 90% of the explainable variance in RGC responses to flashed natural scenes and white noise stimuli. To our knowledge, this is the highest predictive accuracy reported for a neural encoding model of sensory responses. The model was then used to estimate instantaneous receptive fields (iRFs) for large ensembles of stimuli: iRFs characterize a neuron’s moment-by-moment stimulus sensitivity (Goldin et al. 2022) instead of the more typical averaging over stimulus conditions. Analyzing the changes in iRFs over stimulus-defined contexts, we found systematic differences in multi-feature encoding between the four cell types: both feature dimensionality and feature context-dependence were generally higher in parasol than in midget RGCs of the same polarity, and in ON than in OFF RGCs. These results provide a new view of the functional specialization of the primary visual pathways in primates.

## Results

A high fidelity model that reliably predicted RGC responses to visual stimulation was developed and used to determine the feature sensitivity of every individual neuron for every different time point during visual stimulation. Comparing feature sensitivity across stimuli quantified the effective number of stimulus features over which a cell’s sensitivity varied, and the degree to which the sensitivity of the cell to those features varied between stimuli. These two properties were then compared between ON and OFF parasol and midget RGCs to characterize differences in their visual encoding properties.

### CNN-based models predict primate parasol and midget RGC responses with near-ceiling accuracy

To develop high fidelity models of primate retinal output, spiking responses were recorded from four major primate RGC types: ON parasol, ON midget, OFF parasol and OFF midget using large-scale, high-density multielectrode array recordings (Litke et al. 2004; Frechette et al. 2005; Chichilnisky 2001). Recordings were obtained from three isolated retina preparations (two macaques; Datasets A-C) while presenting flashed natural scenes and white noise stimuli at low-photopic ambient luminance. Receptive-field size, spike-triggered average time course, spike-train autocorrelation, and receptive-field mosaics were used to identify nearly complete populations of the four RGC types. These populations were further vetted to remove artifacts due to recording instability and spike sorting errors (Kling et al. 2025) (Methods).

Convolutional neural network (CNN) based models were used to predict the instantaneous spike rate of each RGC from a segment of the visual stimulus (Fig. 1). To infer feature sensitivity from the most accurate response predictions available within each stimulus type, a separate CNN-based model was fitted to flashed natural scenes and to white noise in each dataset. Across datasets, the natural scene and white noise data analyzed included 479 and 1,198 RGCs, respectively. Each model took a movie segment as input and predicted the instantaneous spike rate of each RGC at the end of that segment in 8.3 ms time bins. The model used a two-layer convolutional architecture with a space-feature separable per-cell readout (Klindt et al. 2017), as follows. The convolutional layers performed spatiotemporal filtering that approximated the transformations of upstream retinal circuitry, producing parallel output channels, each a spatial map of activity resulting from a different learned transformation. Each cell’s readout pooled activity over space within every output channel using a single set of spatial weights (corresponding conceptually to the RGC’s dendritic field). A separate set of feature weights then linearly combined the pooled channel responses (corresponding conceptually to weighting inputs from different interneuron types). This state-of-the-art approach for modeling retinal responses (D’Agostino et al. 2026) was augmented with a per-cell trainable output nonlinearity (Methods), which converted the per-cell readout to spike rate, capturing cell-specific rectification, saturation, and gain (see Methods). An exhaustive grid search was performed to identify the optimal hyperparameters, including the number and size of convolutional filters in each layer (see Methods). For each experiment, a small validation dataset was used for this hyperparameter optimization, and the models were thereafter evaluated on a separate test dataset not used in model training or hyperparameter selection.

**Figure 1.**
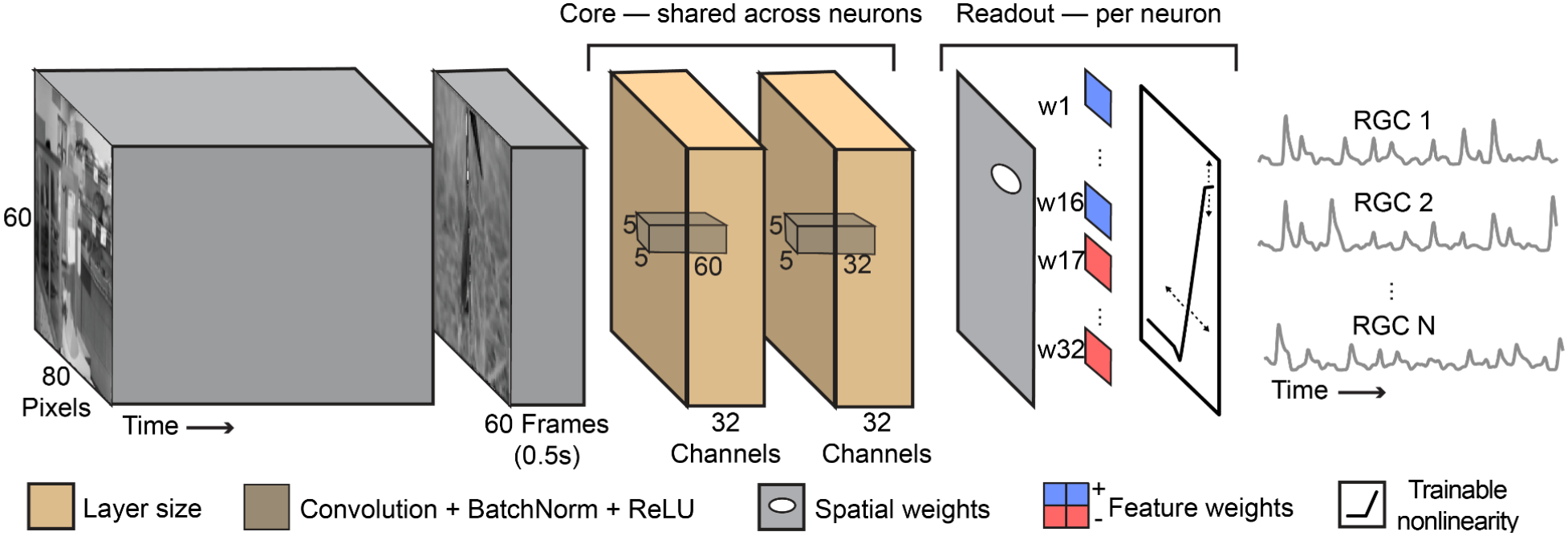
CNN-based model of primate RGC responses. A stimulus movie segment is passed through a convolutional core shared across cells (light tan, layer size; dark tan, convolution, batch normalization and rectification), followed by a cell-specific readout comprising a spatial weight map (white ellipse) and 32 fixed-sign feature weights (blue, positive; red, negative). A trainable nonlinearity converts the readout into the predicted spike rate over time.

Model performance was quantified as the fraction of explainable variance in RGC responses that was explained by the model (FEVE; see Methods), obtained from responses to repeated presentations of a particular stimulus segment. FEVE is bounded by 1, with its ceiling set by the reliability of the neuron’s response: a value of 1 indicates that the model’s predictions were as accurate as possible given the neuron’s own trial-to-trial variability.

The models captured the responses of individual RGCs to held-out flashed natural scenes with high fidelity, reproducing both the timing and magnitude of their spike rate (Fig. 2a shows example RGCs from one of the modeled retinas). Across all four RGC types and all three retinal preparations, median FEVE ranged from 0.87 to 0.96 (Fig. 2b). This high predictive performance was also achieved when the models were trained and tested on white noise stimuli; median FEVE ranged from 0.87 to 0.93 (Fig. 2c). These performance values changed by less than 0.03 when models were trained from different random initializations (Supplementary Fig. 1). Across a range of alternate model architectures tested, this model matched or exceeded the performance of published models (Idrees et al. 2024; D’Agostino et al. 2026; Vystrčilová et al. 2026; Gogliettino et al. 2024).

**Figure 2.**
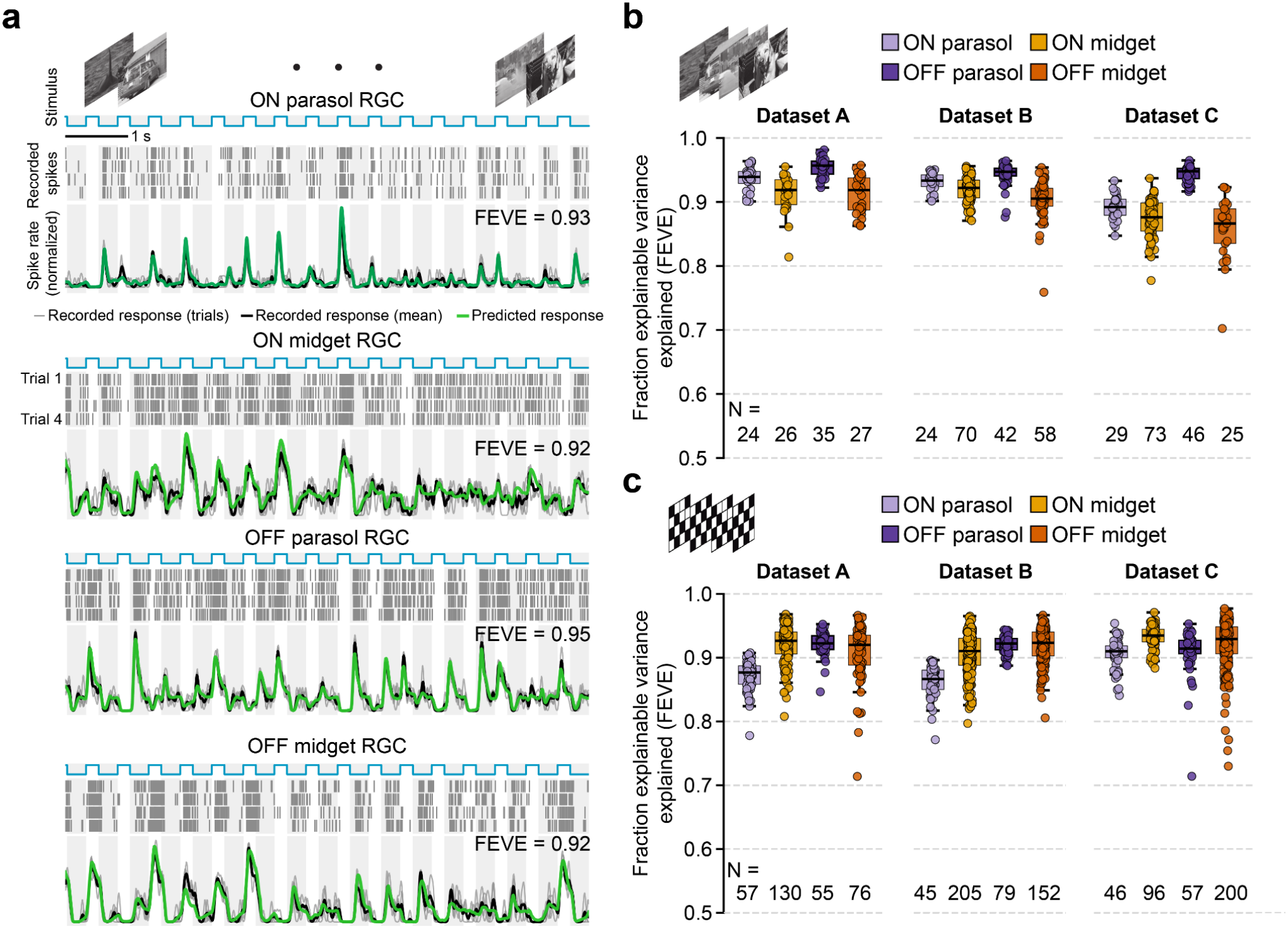
CNN-based models predict primate parasol and midget RGC responses with near-ceiling accuracy. **a**. Responses of four example RGCs, one of each type, to held-out flashed natural scenes. Blue trace, stimulus time course; images were flashed for 201 ms, separated by 301 ms of mean-luminance gray (gray bands). Rasters show recorded spikes across four test-block trials. Below, recorded spike rates for individual trials (thin gray), their mean (black) and model predictions (green), normalized to each cell’s maximum recorded rate. FEVE, fraction of explainable variance explained, is indicated for each cell. **b**. FEVE for models trained on flashed natural scenes, shown separately for retinal preparations (Datasets A–C). Each filled circle represents one cell. Boxes, interquartile range (IQR); center lines, medians; whiskers, 1.5 x IQR. Light purple, ON parasol; light orange, ON midget; dark purple, OFF parasol; dark orange, OFF midget. Number of RGCs per cell type and dataset are shown below each box; the RGCs entering the PR and CV analyses (Figs. 4 and 5) are a subset of these. **c**. Same as in b, but for models trained and tested independently on binary checkerboard white noise.

Together, these results show that a slightly-modified standard CNN architecture, fitted to rigorously curated data, predicts macaque RGC responses at a level approaching the noise ceiling, providing high-fidelity models of RGC responses that form the basis for the analyses that follow.

### Model-derived instantaneous receptive fields (iRFs) reveal changes in sensitivity across stimuli

Although prior studies have shown that RGCs can encode multiple independent features (Liu and Gollisch 2015; Ahn et al. 2020; Fairhall et al. 2006; Sincich et al. 2009; Fitzgerald et al. 2011), it remains unclear whether this multi-feature encoding is similar in the functionally diverse RGC types or instead differs systematically between them. The CNN-based models from Fig. 2 provide a powerful tool to distinguish these possibilities. For each cell and each stimulus, the gradient of the model’s predicted response with respect to each stimulus pixel yielded a spatio-temporal map of the cell’s sensitivity to that particular input, called the cell’s instantaneous receptive field (iRF) (Maheswaranathan et al. 2023; Goldin et al. 2022; Idrees et al. 2024). The accuracy of this measured iRF is crucially dependent on the high performance of the model (see above). For each cell, iRFs were computed for 600 natural scene inputs from the held-out validation set which the model did not see during the training. The spatial components of these iRFs differed between stimuli (Fig. 3), indicating multi-feature sensitivity in all four major cell types. Notably, iRFs of ON and OFF parasol cells appeared to differ more across stimulus-defined contexts than did those of ON and OFF midget cells (Fig. 3). This observation motivated subsequent quantitative comparisons of iRF variation across stimuli for the different RGC types.

**Figure 3.**
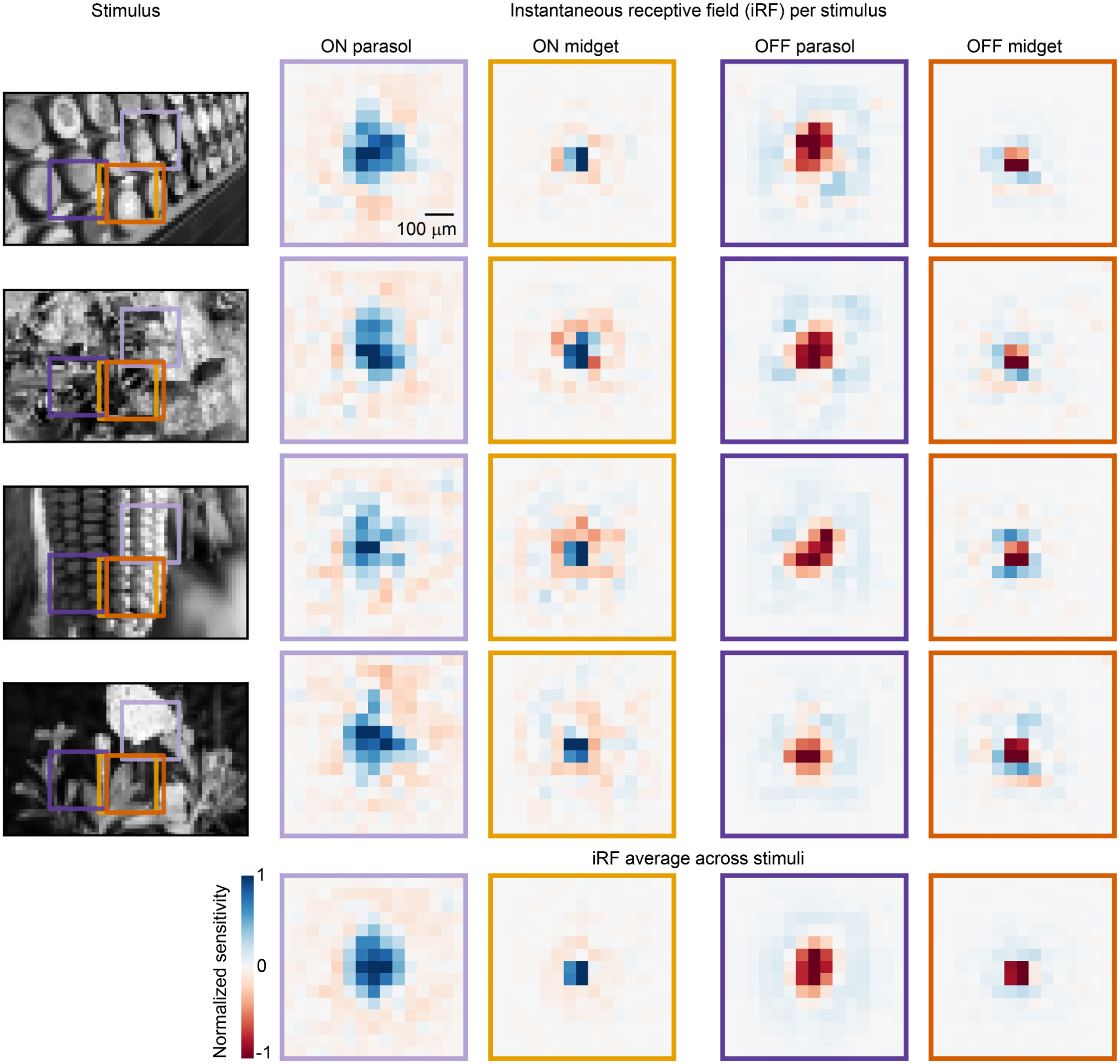
Instantaneous receptive fields (iRFs) recover a sensitivity pattern that can differ from stimulus to stimulus. Spatial components of the iRFs for one representative RGC of each type from a single retina. Columns 2–5 show the four RGCs (light purple, ON parasol; light orange, ON midget; dark purple, OFF parasol; dark orange, OFF midget). **Rows 1–4:** Each row shows a held-out natural scene presented to the model (column 1), with squares marking the analysis window of each example RGC, colored by cell type, followed by the corresponding iRFs for the four RGCs (columns 2–5). Each iRF is the gradient of the model’s predicted response with respect to each stimulus pixel. **Bottom row:** The average receptive field for each RGC, obtained by averaging its iRFs across all stimuli. All iRFs show only the spatial component, evaluated at the time of peak average sensitivity for that RGC. Blue, positive sensitivity; red, negative sensitivity. Each panel is normalized to its own maximum, so colour indicates the spatial pattern of sensitivity rather than its absolute magnitude.

### Parasol RGCs encode higher feature dimensionality than midget RGCs

Using these model-derived iRFs (Fig. 3), the *feature dimensionality* for each cell – the effective number of independent stimulus directions along which its sensitivity departs from its average – was quantified as follows. First, cells whose iRFs were not contained within a spatial analysis window centered on their average iRF were excluded (see Methods). Thereafter, the pixel-wise covariance matrix of the stimulus-specific iRFs was computed for each cell. Next, the iRF covariance matrix was decomposed into eigenvectors and associated eigenvalues to identify orthogonal (independent) directions in stimulus space that account for this covariance. As in principal components analysis, each eigenvalue indicated the amount of variance accounted for by the associated eigenvector.

This geometry is illustrated schematically for a simplified stimulus-space with three dimensions in Fig. 4a; the actual analysis used one dimension per pixel and time point of the iRF window (Methods) and was thus much higher dimensional than this schematic. Because the eigenvalues decreased gradually with increasing rank rather than showing a clear cutoff between dominant and negligible directions (Supplementary Fig. 2), the relative contribution of each direction could not be recovered by simply counting eigenvalues above a threshold. The participation ratio (PR) thus summarized the full eigenvalue spectrum as a continuous estimate of feature dimensionality (Methods). By definition, PR is low when the covariance is concentrated in a small number of directions (left panel of Fig. 4a), reflected by a few large eigenvalues, indicating that a cell’s iRFs are dominated by a small number of independent features. Conversely, the PR increases as the covariance is distributed across more directions (right panel of Fig. 4a), reflected by a more flat eigenvalue spectrum, indicating that more independent features contribute. The upper bound on PR in this analysis was 599, which is one less than the number of iRFs included in the analysis.

**Figure 4.**
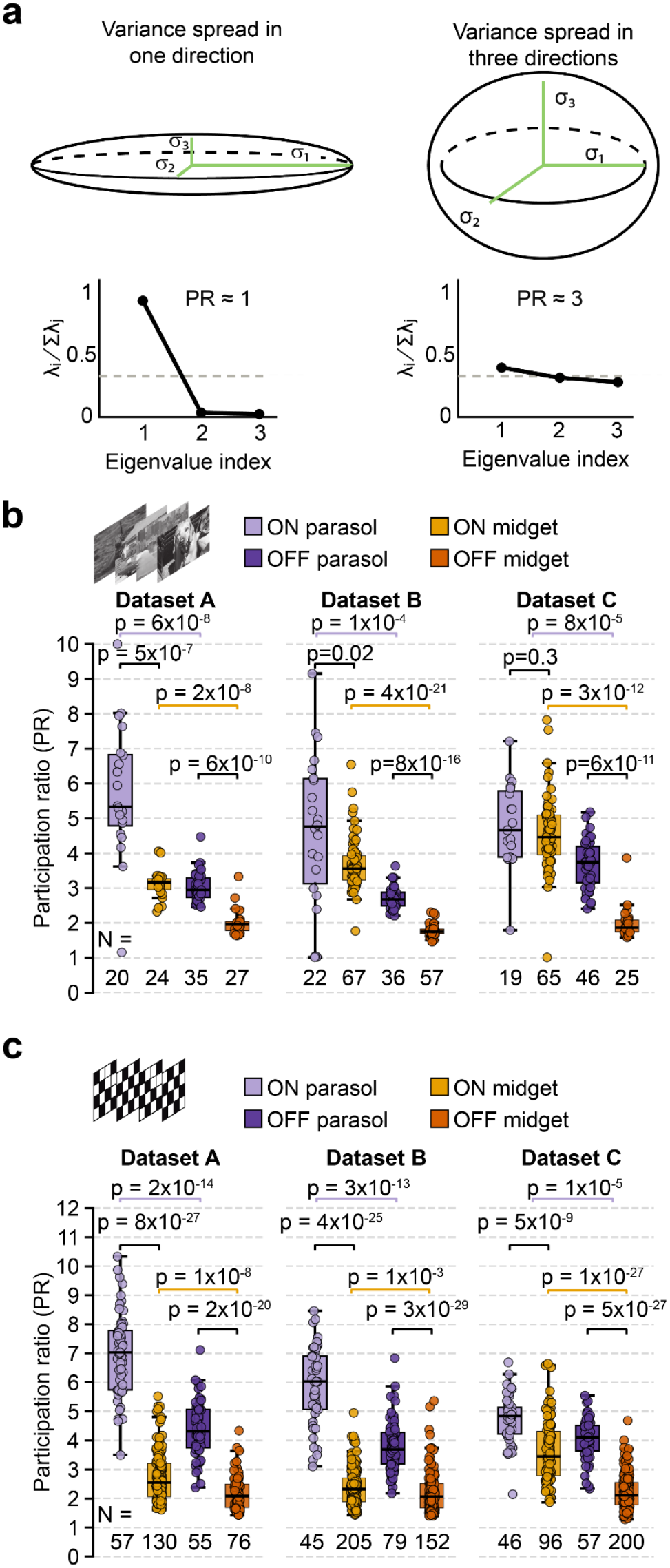
Parasol RGCs encode more feature dimensions than midget RGCs. **a**. The participation ratio (PR) quantifies feature dimensionality, illustrated here for three stimulus-space dimensions; the same calculation is applied to all pixel dimensions in the data. The surface represents the spread of a cell’s iRFs in stimulus space, and the green lines indicate the eigenvectors of the covariance matrix of those iRFs - the independent directions in stimulus space - with lengths corresponding to the standard deviations (σ_1_–σ_3_) along each direction. The eigenvalue associated with each direction is the variance along it, *λ*_i_=*σ*_i_ ^2^, and the spectra below show the eigenvalues normalized by their sum; PR is computed from this spectrum as (∑_i_ *λ*_i_)^2^ / ∑_i_ *λ*_i_^2^ (Methods). **Left**, a flattened ellipsoid, in which variance is concentrated along one direction; the normalized spectrum is dominated by the first eigenvalue, giving PR ≈ 1. **Right**, a sphere, in which variance is distributed equally across all three directions; the normalized spectrum is relatively flat, giving PR ≈ 3. Dashed line, the equal contribution of each direction. **b**. PR for individual RGCs from models trained on flashed natural scenes, computed from each cell’s iRFs for 600 flashed natural scenes the model did not see during training, shown separately for the three datasets. RGCs are the subset whose fitted iRFs lie entirely within the analysis window (Methods). Each filled circle represents one RGC. Boxes, interquartile range (IQR); center lines, medians; whiskers, 1.5 x IQR. Light purple, ON parasol; light orange, ON midget; dark purple, OFF parasol; dark orange, OFF midget. Number of RGCs (N) is shown below each box. Brackets indicate comparisons between cell types (two-sided Mann–Whitney U tests): parasol and midget of the same polarity (black); ON parasol vs OFF parasol (light purple); ON midget vs OFF midget (light orange). **c**. As in b, but for models trained independently on binary checkerboard white noise.

Feature dimensionality differed systematically among the four numerically dominant primate RGC types, with higher median PR in parasol than in midget RGCs of the same polarity and in ON than in OFF RGCs. For the flashed natural scenes model of Dataset A (Fig. 4b, left), median PR was 5.3 (IQR 4.8–6.8) for ON parasol compared with 3.2 (3.0–3.3) for ON midget, and 2.9 (2.7–3.3) for OFF parasol compared with 2.0 (1.8–2.0) for OFF midget (Mann–Whitney U test; ON: p = 5 × 10^−7^, OFF: p = 6 × 10^−10^). Although PR varied across the three retinas, median PR was higher for parasol than for midget RGCs in every dataset and polarity examined (Fig. 4b; all p ≤ 0.02, except for ON RGCs in Dataset C, p = 0.3). Within parasol and midget cells, median PR was consistently higher in ON than in OFF RGCs (all p ≤ 1 × 10^−4^), with these differences often more pronounced than the parasol-midget difference. These observations were consistent across independently initialized models (Supplementary Fig. 3a).

The differences in feature dimensionality among the four RGC types were also preserved under white noise stimulation. This stimulus avoids the spatial correlations in natural scenes that can co-activate neighboring subunits and engage independent features together. As in the case of natural image stimulation (above), in this condition parasol PR exceeded midget PR in every dataset and polarity (Fig. 4c; all p ≤ 5 × 10^−9^). Similarly, ON RGC PR exceeded OFF RGC PR within both parasol and midget cells across all three datasets (all p ≤ 1 × 10^−5^). These differences were robust across independently initialized models (Supplementary Fig. 3b). Thus, despite the different stimulus statistics of flashed natural scenes and white noise, the differences in feature dimensionality among the four RGC types was preserved.

Receptive field size alone could not explain differences in PR across RGC types. ON midget RGCs had higher median PR than OFF parasol RGCs across all three flashed natural scenes datasets (Fig. 4b), despite having smaller receptive field centers (Gauthier et al. 2009). Within each polarity, the parasol-midget differences in PR also usually persisted when the spatial extent of the iRFs was matched by retaining the same number of most-active pixels per cell (Supplementary Fig. 4). RGCs of the two polarities behaved differently. For OFF cells, parasol PR exceeded midget PR at every spatial extent tested, down to the smallest. For ON cells, the two types varied across datasets with clear separation in all three datasets above K = 50 (∼340 μm diameter). OFF parasol RGCs thus encoded more features than OFF midget RGCs even within a comparably small region, while ON parasol RGCs achieved their greater dimensionality in part by pooling over a larger region. Regardless of the underlying mechanism, parasol RGCs encoded more independent features than midget RGCs of the same polarity.

Together, these analyses revealed systematic differences in feature dimensionality along both the parasol-midget and ON-OFF axes of retinal organization, with parasol RGCs generally encoding more independent stimulus features than midget RGCs of the same polarity, and ON RGCs encoding more than OFF RGCs. These differences were robust across datasets, independent model fits, and the stimulus statistics tested here.

### Parasol RGCs exhibit higher feature context-dependence than midget RGCs

Feature dimensionality (above) quantifies the number of effective stimulus features or directions to which a cell is sensitive. Which of those directions dominate can therefore vary with stimulus content, such that the features contributing to a cell’s response may depend on the stimulus it receives (Turner et al. 2018; Rivlin-Etzion et al. 2012; Deny et al. 2017; Liu and Gollisch 2015; Goldin et al. 2022). Whether the magnitude of this context-dependent variation in feature sensitivity also differs systematically across cell types remains unclear. We refer to this property as *feature context-dependence*, and it is distinct from the feature dimensionality probed above. For example, a cell can have high feature dimensionality but low context-dependence if a cell encodes many independent features but its sensitivity varies little across stimuli. Conversely, a cell can have relatively low dimensionality but high context-dependence if the relative sensitivity to its few features changes substantially with the stimulus.

Feature context-dependence was assessed from how the direction of a cell’s iRF changed across stimuli. For each cell, circular variance (CV) quantified this directional spread in iRF vectors across stimulus contexts (Methods). CV is near zero when the iRFs for all stimuli all point in essentially the same direction in stimulus space, and CV is larger when feature sensitivity varies more between stimuli. This is illustrated schematically in Figure 5a. Because CV depends on direction, a pure gain change across stimuli without an associated change in encoded feature would yield a CV near zero. The CV measure thus isolates changes in what the cell encodes from changes in how strongly it responds.

**Figure 5.**
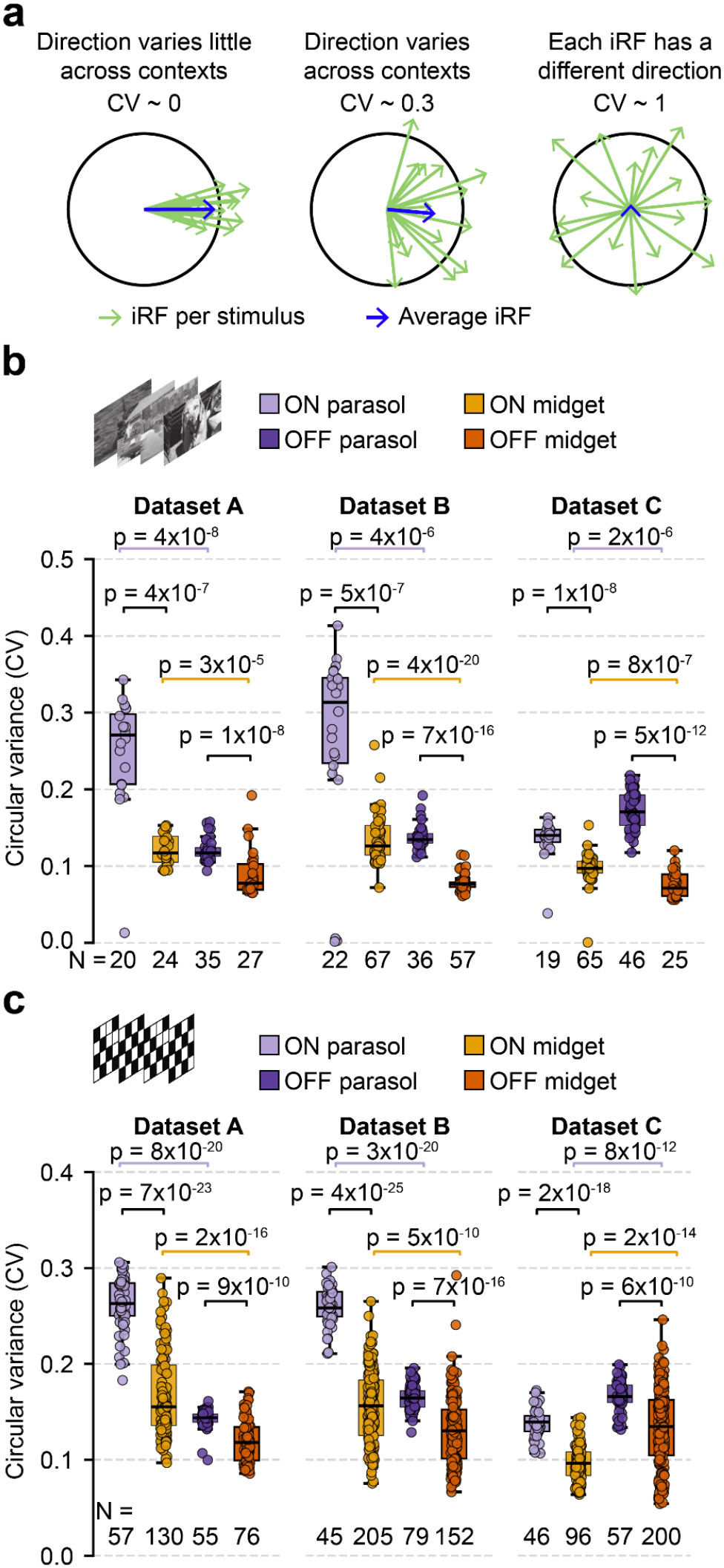
Parasol RGCs show greater feature context-dependence than midget RGCs. **a**. Circular variance (CV) quantifies feature context-dependence. Each iRF is a vector in the full D-dimensional stimulus space of the analysis window; the schematic shows two dimensions. Each green arrow represents an iRF for one stimulus: its direction specifies the feature direction to which the RGC is sensitive, and its length indicates gain. The blue arrow is the mean iRF, obtained by vector-averaging the green arrows. The black circle marks the maximum possible average-vector magnitude, attained when all iRFs point in the same direction. CV measures the fractional shortfall of the mean-vector magnitude from this maximum (Methods). **Left**, all iRFs point in the same direction, the mean vector reaches the maximum and there is no shortfall (CV ≈ 0). **Middle**, iRF directions vary modestly, reducing the mean via vector cancellation to roughly two-thirds of the maximum, a shortfall of about one third (CV ≈ 0.3), spanning the range observed in recorded cells. **Right**, directions vary widely and vector cancellation causes the mean vector to have near zero length. This causes a shortfall approaching the maximum possible value (CV ≈ 1), an extreme not observed in the data. **b**. CV for individual RGCs in models trained on flashed natural scenes, computed from each RGC’s iRFs for 600 held-out natural scenes, shown separately for the three datasets. RGCs are the subset whose fitted iRFs lie entirely within the analysis window (Methods). Each filled circle represents one RGC. Boxes, interquartile range (IQR); center lines, medians; whiskers, 1.5 x IQR. Light purple, ON parasol; light orange, ON midget; dark purple, OFF parasol; dark orange, OFF midget. Number of RGCs (N) is shown below each box. Brackets indicate comparisons between cell types (two-sided Mann–Whitney U tests): parasol and midget of the same polarity (black); ON parasol vs OFF parasol (light purple); ON midget vs OFF midget (light orange). **c**. As in b, but for models trained independently on binary checkerboard white noise.

Feature context-dependence differed systematically among the four RGC types, with greater context-dependence in parasol than in midget RGCs of the same polarity. For the flashed natural scenes model of Dataset A, median CV was 0.27 (IQR 0.21–0.30) for ON parasol compared with 0.12 (0.10–0.14) for ON midget, and 0.12 (0.11–0.12) for OFF parasol compared with 0.08 (0.07–0.10) for OFF midget (Mann–Whitney U test; ON: p = 4 × 10^−7^, OFF: p = 1 × 10^−8^). While absolute CV values varied across the three retinas, the parasol–midget difference was present in every retina and polarity examined (Fig. 5b; all p ≤ 5 × 10^−7^), indicating that stimulus context changes feature sensitivity in parasol RGCs more strongly than in midget RGCs. Within parasol and midget cells, CV also differed between ON and OFF RGCs with ON RGCs exhibiting greater context-dependence than OFF RGCs in Datasets A and B. In Dataset C this ordering was preserved in midget RGCs but reversed in parasol RGCs. These observations were consistent across independently initialized models (Supplementary Fig. 5a).

The differences in feature context-dependence among the four RGC types also extended to spatiotemporal white noise stimulation. Repeating the analysis on models trained with white noise gave similar results (Fig. 5c; all p ≤ 9 × 10^−10^), with parasol CV exceeding midget CV for the same polarity in every dataset. Differences between ON and OFF RGCs were also observed within both parasol and midget cells, with greater context-dependence in ON than in OFF RGCs in Datasets A and B, but the reverse in Dataset C. These differences were robust across independently initialized models (Supplementary Fig. 5b). Thus, differences in feature context-dependence along both parasol-midget and ON-OFF axes were not specific to the statistics of natural scenes, although the direction of ON-OFF differences varied across retinas.

The matched-spatial-extent comparison was used to test whether larger receptive field sizes could account for the higher CV in parasol cells. The analysis compared parasol and midget CV after retaining the same number of most active pixels per cell (top-*K*; Methods). CV increased with the spatial extent included in the analysis in both cell types (Supplementary Fig. 6), indicating that the spatial extent contributing to each iRF does shape how strongly feature sensitivity varies across stimuli. At matched extents, however, parasol CV remained above midget CV in both polarities, down to regions smaller than a midget receptive field (small values of *K* in Supplementary Fig. 6).

Together, these analyses revealed systematic differences in feature context-dependence along both the parasol-midget and ON-OFF axes of retinal organization, with the sensitivity of parasol RGCs to stimulus features being more strongly affected by context than that of midget RGCs of the same polarity, and generally more so in ON than in OFF RGCs.

## Discussion

This study reveals that the four dominant primate RGC types - ON parasol, ON midget, OFF parasol and OFF midget - differ systematically in how they encode multiple stimulus features from flashed natural scenes and white noise stimuli. Using encoding models that approach maximum achievable performance to quantify feature encoding, we find that both feature dimensionality and feature context-dependence were generally higher in parasol than in midget RGCs of the same polarity. Similarly, both measures were usually higher in ON than in OFF RGCs within the parasol and midget populations. This suggests that parasol cells, compared with midget RGCs, and ON RGCs compared with their OFF counterparts, are generally sensitive to a broader repertoire of stimulus features, and their sensitivity to those features changes more strongly between stimulus contexts. Analyses that control for receptive field size indicate that it appears to be insufficient to explain either difference between parasol and midget RGCs. Moreover, ON midget RGCs, despite having smaller receptive fields (Gauthier et al. 2009) had similar or higher feature dimensionality than OFF parasol RGCs. The extent of multi-feature encoding is therefore not consistent between neuron types, but varies systematically between them.

Prior studies have shown that RGCs can encode multiple features. Approaches including spike-triggered covariance (STC) (Samengo and Gollisch 2013; de Ruyter van Steveninck and Bialek 1988; Schwartz et al. 2002), maximally informative dimensions (MID) (Sharpee et al. 2004) and information theory have been used to identify multiple independent features encoded by RGCs (Wang et al. 2022; Liu and Gollisch 2015; Ahn et al. 2020; Fairhall et al. 2006; Sincich et al. 2009; Fitzgerald et al. 2011) and to show that the sensitivity of those features can in some cases depend on stimulus conditions (Turner et al. 2018; Rivlin-Etzion et al. 2012; Deny et al. 2017; Liu and Gollisch 2015; Goldin et al. 2022). These studies established that multi-feature encoding occurs without resolving whether its extent varies between cell types. By deriving both measures from a single model fitted to large, simultaneously-recorded populations of RGCs, we show that both feature dimensionality and feature context-dependence differ systematically between cell types, with parasol RGCs higher on both axes than midget RGCs of same polarity.

These coding differences complement the established characterization of stimulus tuning and spatial integration in primate RGCs (Manookin and Rieke 2026; Kling et al. 2024; Field and Chichilnisky 2007; Bernstein and Puthussery 2026). Parasol cells are known to have larger receptive fields at comparable retinal eccentricities (Chichilnisky and Kalmar 2002; Croner and Kaplan 1995), more transient light responses (Gouras 1968; “de Monasterio” and Gouras 1975; “de Monasterio” 1978; Kling et al. 2025) and greater sensitivity to luminance contrast (Kaplan and Shapley 1986; Croner and Kaplan 1995), preferentially encoding coarser spatial structure and motion, whereas, midget cells convey finer spatial detail (Soto et al. 2020; Brackbill et al. 2020). Functional asymmetries are also well established between the ON and OFF pathways, with ON RGCs exhibiting larger receptive fields, more transient light responses and more linear contrast responses than OFF RGCs (Chichilnisky and Kalmar 2002; Soto et al. 2020). Nonlinear spatial integration has been characterized in parasol (Turner and Rieke 2016; Crook et al. 2008) and OFF midget cells (Freeman et al. 2015) with stronger nonlinear integration in ON than in OFF parasol RGCs (Turner and Rieke 2016). Recent marmoset studies have further revealed differences across cell types in subunit rectification and in the contribution of local spatial contrast to responses to natural stimuli (Sridhar et al. 2026; Karamanlis et al. 2025). Previous work has also demonstrated cell-type-specific differences in how responses depend on stimulus location and on preceding and current image content (Krüppel et al. 2023; Deny et al. 2017). Local receptive-field measurements and modeling have further shown that the spatial pattern and polarity of sensitivity can change across natural images, and that these changes can be predicted using gradients of nonlinear encoding models (Goldin et al. 2022). Our analysis extends this work by jointly quantifying the effective dimensionality of variation in model-derived instantaneous receptive fields and the context-dependence of those variations. For both flashed natural scenes and white noise, these measures were generally greater in parasol than in midget RGCs of the same polarity, and in ON than in OFF RGCs. These findings reveal differences in stimulus-dependent sensitivity that complement their established differences in average tuning.

To quantify these cell type differences in multi-feature encoding, a differentiable model of RGC responses was used that allowed for the stimulus-response transformation to be interrogated locally for each stimulus (Goldin et al. 2022; Maheswaranathan et al. 2023; Idrees et al. 2024). This requires accurate predictions, and convolutional neural networks (CNNs) based models rank among the most accurate models of retinal output (Vystrčilová et al. 2026; McIntosh et al. 2016; Batty et al. 2016; Shah et al. 2022; Maheswaranathan et al. 2023; Gogliettino et al. 2024; Idrees et al. 2024; D’Agostino et al. 2026). This holds in the primate retina also, where CNN-based models applied to parasol and midget RGCs outperform classical linear-nonlinear models (Idrees et al. 2024; Shah et al. 2022; Batty et al. 2016; Gogliettino et al. 2024). Despite this success, prior work left substantial explainable variance uncaptured: FEVE ranged from 0.45-0.71 across recent cross-laboratory benchmarks (D’Agostino et al. 2026), and even our own prior work reached only ∼0.8 (Idrees et al. 2024). For models to serve as a basis for interpreting neural computations, however, predictive performance must be sufficiently high that model-derived properties can be distinguished from artifacts of model error. This requirement is particularly stringent when probing moment-by-moment computations, where the analysis depends directly on stimulus-specific model predictions. By reaching FEVE of ∼0.9, the present work captured ∼½ of the remaining unexplained variance relative to our own previous work, and more than ∼¾ of the unexplained variance relative to earlier work by others.

This goal was achieved by combining architectural flexibility with rigorous data curation. The models used in this study build on established CNN architectures, using spatiotemporal convolutional layers and a space-feature separable per-cell readout (Klindt et al. 2017), but they extend this framework in two ways that together account for its near-ceiling accuracy. First, the response nonlinearity was allowed to be learned independently for each RGC through a fully trainable activation function (Geadah et al. 2024), enabling a shared convolutional representation to accommodate cell-specific differences in rectification, saturation, and gain. Second, data curation was treated as an integral component of model accuracy, recognizing that artifacts in recording and analysis can distort the stimulus-response relationship twice: at fitting where it corrupts what the model learns, and at inference where it limits how well performance can be measured. Unreliable responses resulting from weakly modulated cells, unstable firing rates, and imperfect spike sorting carry cell-consistent structure that the model attempts to fit rather than ignore, and because the convolutional core is shared, a few unreliable cells can reduce prediction accuracy for the entire population. Pushing a model’s predictive performance towards its maximum approachable limit is consequential in its own right, beyond enabling the analyses presented here. For example, models used to design stimuli that selectively manipulate the activity of specific retinal cell types must faithfully capture retinal responses to achieve high selectivity (Ghazavi et al. 2026).

Several limitations define the scope of these findings. PR was computed from unnormalized iRFs and therefore reflects changes in both the strength and selectivity of each cell’s sensitivity across stimuli. Variation along the mean iRF direction accounted for 40%–70% of total iRF variance (data not shown), consistent with substantial gain modulation. The concentration of variance along this axis can lower PR and obscure the dimensionality of changes in feature selectivity. Projecting out the mean iRF direction could allow the dimensionality of the remaining variation to be estimated separately. Relatedly, if some of the iRF variance reflects noise rather than genuine changes in feature sensitivity, PR may overestimate feature dimensionality. Accounting for the potential contribution of noise in the PR calculation could improve the accuracy of these estimates.

The recordings sampled a limited range of visual conditions and retinal eccentricities. The models were trained on RGC recordings to black-and-white stimuli, obtained at a single low-photopic light level; changes in ambient luminance can qualitatively alter retinal output (Pearson and Kerschensteiner 2015; Demb 2008; Tikidji-Hamburyan et al. 2015). Additionally, all recordings were obtained at peripheral eccentricities. Receptive field and dendritic field size, cell density and convergence, temporal response kinetics all vary systematically with eccentricity (Watanabe and Rodieck 1989; Gauthier et al. 2009; Sinha et al. 2017; Croner and Kaplan 1995; Dacey and Petersen 1992). Whether feature dimensionality and feature context-dependence change with luminance, chromatic content, or eccentricity remains to be determined and is an important topic for future study.

Spatial resolution of the model inputs may also influence the estimated differences in feature dimensionality and context-dependence. Model input pixels subtended 42.5 µm on the retina for natural scenes and 85 µm for white noise. If the subunits driving midget RGCs are smaller than parasol subunits, a single pixel could drive more midget subunits together, lowering their estimated dimensionality. The matched spatial extent analysis (Supplementary Figs. 4, 6) matches pixel counts at the existing resolution but does not account for differences in subunit sizes. Spatial correlations in natural scenes could have a similar effect. White noise stimuli with finer independently varying spatial elements may be needed to determine how much the measured difference depends on subunit sizes.

Another limitation of this study is that stimulus-specific sensitivity was derived from gradients through predictive models rather than direct electrophysiological measurements. Although the models achieve near-ceiling prediction accuracy, similar stimulus–response mappings could in principle be achieved through different underlying computations in the model and retina. Prior studies (Goldin et al. 2022; Idrees et al. 2024) have, however, validated the model-derived estimates of instantaneous receptive fields, showing that they recapitulate direct measurements in conditions where such measurements are obtainable. Moreover, the consistency in PR and CV measures obtained by models trained from different random initializations reduces the likelihood that these findings are caused by idiosyncrasies in individual models.

Despite these limitations, our results speak to a broader shift in how receptive fields are conceived: they are increasingly recognized as dynamic, changing with the visual conditions under which neurons operate. Our findings show that this flexibility is systematically structured across RGC cell types: how much a neuron’s sensitivity is reshaped by its input is as characteristic of its class as what that neuron responds to. Treating feature dimensionality and feature context-dependence as measurable properties of a cell type, rather than generic properties of individual neurons, makes a new set of questions tractable. For example, which circuit elements set these axes? Is the ordering we find in the retina preserved or reshaped in the thalamic and cortical targets of the magnocellular and parvocellular pathways? It also highlights a broader possibility: that some functional diversity traditionally attributed to discrete cell types may instead reflect distinct computational states of a shared underlying circuit, shaped by adaptation and visual context. Because both measures require only a differentiable model that predicts responses accurately, they can be investigated wherever such models exist, making the dimensionality and context-dependence of a representation axes along which many neural populations can be compared.

## Methods

### Experimental recording

Retinas were obtained from terminally anesthetized macaque monkeys (Macaca mulatta, Macaca fascicularis) used by other laboratories, in accordance with Stanford Institutional Animal Care and Use Committee guidelines. Eyes were hemisected and the vitreous removed. Segments of retina approximately 2 × 3 mm, with the pigment epithelium attached, were dissected at eccentricities of 14.5, 15 and 6 mm (preparations 2025-06-10-10, 2025-06-10-12 and 2025-10-23-6; the first two were separate pieces from the same animal) and placed ganglion cell side down on a custom 512-electrode array (16 × 32 triangular grid, 60 µm pitch, ∼1 × 2 mm) (Litke et al. 2004), held in place with a transparent dialysis membrane and superfused with oxygenated, bicarbonate-buffered Ames’ solution at 31–35 °C. Voltage signals were band-pass filtered, amplified and digitized at 20 kHz (Litke et al. 2004). The three preparations 2025-06-10-10, 2025-06-10-12 and 2025-10-23-6 are referred to as Datasets A, B, and C, respectively.

Stimuli were presented on a gamma-corrected 640 × 480 pixel CRT monitor refreshing at 120 Hz (119.5 Hz measured) and focused on the photoreceptor layer, where one pixel measured ∼5.3 µm. Mean illumination produced 800–2200, 800–2200 and 400–900 photoisomerizations per second in L, M and S cones, respectively. Two stimuli were used. White noise consisted of a binary checkerboard of 40 × 30 checkers (85 µm, ±48% contrast) refreshed every 16.7 ms (33.5 ms in Dataset C), presented as 20 repeats (12 in Dataset C) of a fixed 30 s test segment (7.5 s) followed by a unique 150 s fitting segment (67.5 s); in the first two Datasets alternate repeats were spatially jittered (by a random fraction of a checker) and used only for receptive-field mapping. Natural scenes were 8-bit grayscale ImageNet images (Russakovsky et al. 2015) presented at 160 × 320 pixels (∼10.6 µm per pixel), each flashed for 201 ms and followed by 301 ms of gray at the mean luminance. 10,000 unique images were shown in ten blocks of 1,000, each followed by a fixed set of 150 test images (Kling et al. 2025). In alternate blocks the flash lasted 100 ms and the gray 400 ms; these blocks were not used for modeling.

### Spike sorting

Spikes were sorted with YASS (Lee et al. 2020). Because a single cell can be split across clusters, the electrical image (EI) of each unit, its mean spatiotemporal voltage footprint across the array (Li et al. 2015; Litke et al. 2004), was computed, and units whose EIs were correlated above 0.8 were merged and their EIs and receptive fields recomputed. Units with EIs indicating an axon only, or a soma at the edge of the array, were excluded. EI matching between the white-noise and natural-scene runs of each Dataset carried cell-type labels from the former to the latter.

### Cell type identification

Cell types were identified from white-noise responses as described previously (Field et al. 2007; Kling et al. 2024; Chichilnisky 2001). The spike-triggered average (STA) of each cell was computed by reverse correlation; significant checkers were those whose STA amplitude in the peak frame exceeded three times its standard error, the spatial receptive field was fit with a two-dimensional Gaussian, and the time course was averaged over the significant checkers. Cells were clustered manually on receptive-field diameter, principal components of the time course and the spike-train autocorrelation, and clusters were assigned to known types using these properties and the mosaic organization of receptive fields (Field et al. 2007; DeVries and Baylor 1997; Gauthier et al. 2009). Nearly complete populations of ON and OFF parasol and midget cells were identified in every Dataset; other RGC types were not analyzed.

### Data curation

Curation prioritized uniformity within each type: cells whose STA time-course kinetics or interspike-interval distributions were outliers relative to the other cells of their type were excluded, so that each modeled population had consistent response kinetics and firing statistics (Kling et al. 2025). Two quantitative criteria were then applied. Trial-to-trial consistency, the mean pairwise Pearson correlation between responses to repeats of the test block (smoothed with a Gaussian, *σ* ≈ 83 ms), was required to be at least 0.6, excluding repeats in which the cell fired fewer than 90% of its median spike count. The fraction of interspike intervals shorter than 2 ms was required to be at most 0.1%. Cells with unstable responses across repeats, with STAs or EIs indicating contamination, or with receptive fields near the edge of the microscope aperture were also excluded.

The resulting populations comprised highly curated RGCs that were used for model fitting and analysis. Cell types are listed below in the order ON parasol, ON midget, OFF parasol, and OFF midget. For white noise, Dataset A contained 57, 130, 55, and 76 cells (318 total); Dataset B, 45, 205, 79, and 152 (481 total); and Dataset C, 46, 96, 57, and 200 (399 total). For natural scenes, Dataset A contained 24, 26, 35, 27 cells (112 total); Dataset B, 24, 70, 42, and 58 (194 total); and Dataset C, 29, 73, 46 and 25 (173 total).

Stimulus repeats with unstable firing rates were excluded for all cells: one natural-scene block in each of Dataset A and Dataset B, leaving 4, 4 and 5 blocks (4,000–5,000 unique training images and 4–5 repeats of the test images), and the first two white-noise repeats in Dataset C.

### Response and stimulus preprocessing

Spike times were aligned to the display using the TTL pulses emitted every 60 frames (natural scenes) or 100 frames (white noise), counted in one-frame bins (8.37 ms), smoothed with a Gaussian kernel (*σ* = 16.7 ms) and divided by each cell’s maximum rate in the training data. Natural scenes were represented at 42.5 µm per pixel on a 60 × 80 grid, the images being downsampled 4-fold to 40 × 80 pixels and padded with gray rows. White noise was represented at its native checker resolution, 85 µm per pixel on a 30 × 40 grid. Intensities were expressed as contrast about the gray level. The model input for each frame was the stimulus over the preceding 60 frames (502 ms) for natural scenes and 40 frames (335 ms) for white noise. The repeated test block was reserved for evaluation; of the remaining data, 85% was used for training and 15% was held out as a validation set. This validation set was used for selecting optimal hyperparameters for the model, and for the feature dimensionality and context-dependence analyses.

### Model fitting

A separate model was fit to each of three datasets under each of two stimulus types (natural scenes, white noise) resulting in a total of six models. To accurately estimate iRFs, model accuracy for each stimulus type is more important than generalization between stimulus types: for this reason, the most accurate models available for each stimulus type were used, which are the ones fit to data from a single stimulus type.

Each model consisted of a convolutional core shared by all cells and a readout specific to each cell (McIntosh et al. 2016; Klindt et al. 2017; D’Agostino et al. 2026). The 60 × 60 × 80 input for natural scenes, or 40 × 30 × 40 for white noise, was passed through two convolutional layers of 32 filters each (5 × 5 pixels x 60 frames, 40 for white noise, then 5 × 5 pixels x 32 channels; stride 1, zero padding), each followed by batch normalization and rectification. Each cell’s readout pooled the resulting 32-channel map with a spatial weight map obtained by a softmax over space (temperature 0.5, ensuring a sparse non-negative distribution over pixels), combined the channels with 32 feature weights parameterized as squares of fixed sign (16 positive, 16 negative), and passed the result through a trainable nonlinearity

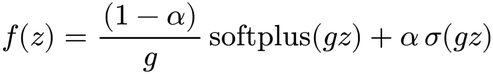

with a per-cell saturation α ∈ (0, 1) and gain g > 0 (Geadah et al. 2024), initialized at α ≈ 0.54 and g ≈ 2.13. All other weights were initialized with the Glorot/xavier uniform scheme. Parameters were fit by minimizing the Poisson negative log-likelihood of the normalized responses using Adam (Kingma and Ba 2014) (learning rate 10^−2^, batch size 256; 20 epochs for natural-scene models, 50 for white-noise models; the learning rate was halved after 5 epochs without a 0.1% relative improvement in validation loss), with an L1 penalty of 10^−4^ on the readout weights for both stimulus types, and 10^−5^ on the core weights for natural-scene models only (no core L1 penalty for white-noise models). Poisson loss was evaluated on the validation set (which is different from the test set used to evaluate the model performance) after every epoch, and the checkpoint with the lowest validation loss over the full training run was retained for all subsequent analyses. The number of convolutional layers, filters per layer and kernel size, together with normalization placement/type, learning rate, and temporal window length, were optimized by an exhaustive grid search on validation loss. Models were implemented in JAx/Flax.

Model accuracy was quantified on the repeated test block as the fraction of explainable variance explained (FEVE), corrected for trial-to-trial noise by a split-half procedure. The test repeats were randomly divided into halves with mean responses 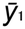and 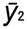, the noise variance was estimated as

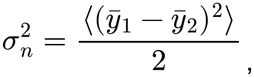

and

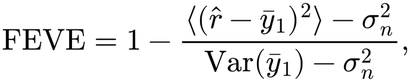

where 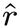is the model prediction and ⟨ · ⟩ denotes the mean over time, averaged over 100 random splits. A FEVE of 1 indicates that the prediction matches one half of the trials as closely as the other half does. FEVE is reported as the median across cells of each type.

For each dataset and stimulus type, multiple models differing only in random initialization seed were fit to assess the reproducibility of downstream analyses (5 seeds for natural-scene models, 4 for white-noise models). For each combination of dataset and stimulus type, the models were ranked by predictive performance, and the median-ranked model was selected for detailed analysis.

### Instantaneous receptive fields

For each cell *c* and stimulus *s*, the instantaneous receptive field (iRF) was computed as the gradient of the model’s predicted response with respect to every pixel of that stimulus,

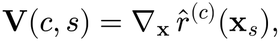

where 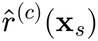is the model’s predicted response of cell *c* to stimulus x_*s*_, with x_*s*_ ∈ ℝ^*T ×H ×W*^ denoting the stimulus (frames x rows x columns, matching the model input). The resulting tensor **V**(*c,s*) has the same shape as the stimulus, each entry giving the sensitivity of the predicted response to the corresponding stimulus pixel. It is referred to as that cell’s instantaneous receptive field (iRF) for that stimulus. Gradients were obtained by reverse-mode automatic differentiation: a single vector–Jacobian product per stimulus yields the gradients of all cells simultaneously, and its forward pass additionally provides the predicted responses at no extra cost. Every quantity below is computed separately for each cell, and the cell index is suppressed from here on.

iRFs were computed for *S* stimulus contexts drawn from the validation split of each dataset. Natural scenes were presented to the model as discrete flashes separated by gray periods, as in the electrophysiology recordings. Evaluating the iRF for a flashed scene required specifying where the flash began within the model’s *T*-frame input window. This position was chosen separately for each cell to align the flash onset with the start of its dominant temporal sensitivity lobe. To do this, iRFs were first computed for 50 calibration scenes with the flash onset at a common reference position. For each cell, the unnormalized iRFs were averaged across scenes, and the spatial *L*_2_ norm of the mean iRF was computed at each frame to obtain a temporal sensitivity profile. The largest peak within the final 20 frames was identified, and the start of the lobe was defined as the earliest frame in the contiguous segment leading up to the peak at or above 25% of its value. While the absolute PR and CV values varied with the exact flash placement, the differences between parasol and midget RGCs of same polarity persisted for placements that covered the rising edge and peak of temporal iRF dominant lobe (Supplementary Fig. 7).

For white noise, stimulus contexts were sampled at least *T* frames apart so that no two windows shared frames. For both stimulus types, contexts were deduplicated so that each underlying stimulus was sampled only once. The analysis included *S* = 600 contexts per natural-scene dataset and *S* = 1,024 per white-noise dataset.

Because a full-frame iRF is dominated by pixels far outside a cell’s receptive field, each cell’s iRFs were cropped to a window centered on its own receptive field. Window placement was determined in a separate probe pass: full-frame gradients were computed for a small subset of stimuli, averaged across stimuli to suppress per-stimulus noise while preserving the temporal kernel, and collapsed to a single spatial map by taking the standard deviation across time. A two-dimensional Gaussian was fit to this spatial map, and the window was centered on the fitted center. Windows were 15 × 15 pixels for natural scenes (638 µm at 42.5 µm per pixel) and 8 × 8 pixels for white noise (680 µm at 85 µm per pixel), so that the spatial extent analyzed was closely matched across stimulus types despite the different pixel counts.

For natural scenes, the leading 20 frames of each temporal window history, *T*[:20], were discarded, since the gradients at those lags were nearly 0. White-noise windows were retained in full. The retained temporal extent was therefore 40 frames (335 ms) for both stimulus types. All subsequent analyses operate on these cropped iRFs, of dimensionality *D*= (40 frames) x (window pixels). *D* = 9,000 for natural scenes and 2,560 for white noise.

### Cells excluded for PR and CV analyses

Because the analysis window placement was clipped to remain inside the stimulus frame, a cell whose receptive field center falls near the frame edge receives a window that is not centered on its receptive field and may capture only part of it, yielding degenerate estimates of both participation ratio (PR) and circular variance (CV). To identify these cells, a two-dimensional Gaussian was fit per cell to its window-averaged spatial map, and the fraction of the fitted ellipse’s area falling inside the window was computed. A cell was excluded whenever this fraction fell below 1, that is, whenever its fitted receptive field was not fully contained. For the natural scenes models, the number of RGCs excluded were 6 out of 112 for Dataset A, 12 out of 194 for Dataset B and 18 out of 173 for Dataset C. For white noise models, the iRFs for all RGCs were within the analysis window and hence all RGCs were included in the analysis.

### Feature dimensionality: participation ratio (PR)

The goal was to estimate how many distinct features a cell is sensitive to across the stimulus ensemble. Each stimulus contributes one flattened iRF, **v** (*s*) = vec(**V**(*c,s*)) ∈ ℝ^*D*^with *D* = (retained frames) x (window pixels), so the ensemble gives *S* points in *D*-dimensional stimulus space.

The iRF vectors were then mean-centered,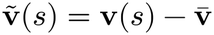, to remove the effect of a cell’s mean sensitivity, so that the covariance describes the spread of the iRFs around their mean direction rather than being dominated by that mean direction.

Stacking the *S* centered vectors 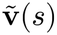as the rows of an *S × D* matrix 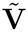gives a cloud of *S* points in the *D*-dimensional stimulus space. The covariance 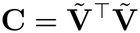describes the shape of this cloud. A cell sensitive to multiple distinct features produces a cloud that extends along multiple independent directions in stimulus space. These directions were obtained by eigendecomposing **C** = **EΛE** ^**⊤**^, where the columns of **E** are orthonormal eigenvectors **e**_*i*_ and **Λ** is diagonal with entries λ_*i*_, with *i* = 1,2, … indexing the eigenvalues in decreasing order. Each eigenvector is an orthogonal direction in stimulus space along which the cell’s sensitivity varies across the ensemble, and its eigenvalue λ_*i*_ gives the variance along that direction, measuring how much of the cell’s variation across stimuli it accounts for. Because *S* ≪ *D*, the eigenvalues were computed from the *S* × *S* Gram matrix 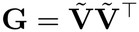, which has the same nonzero eigenvalues as *C*. Any constant scaling of either matrix cancels in the participation ratio below.

Feature dimensionality was then summarized from the eigenvalue spectrum {λ_*i*_} by the participation ratio,

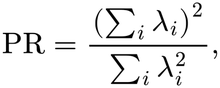

computed over the full spectrum. Because the mean-centered matrix has rank at most *S* − 1, PR is bounded between 1 and *S* − 1. It takes the value 1 when all variation is confined to a single direction and increases as the variance is distributed more evenly across multiple directions, indicating that more independent feature dimensions contribute to the cell’s sensitivity. Unlike a count of eigenvalues exceeding a threshold, PR requires no cutoff and varies continuously, which is important here because the eigenvalue spectra decay gradually rather than separating into dominant and negligible components.

### Feature context-dependence: circular variance (CV)

Feature context-dependence was computed from the same flattened iRF vectors **v** (*s*). Each iRF is a direction in the *D*-dimensional stimulus space. A cell whose sensitivity is static produces iRFs that all point in the same direction and differ only in length as gain varies across stimuli. In contrast, a cell whose sensitivity depends on stimulus content produces iRFs that point in different directions as the relative weighting of its underlying features changes. Thus, context-dependence can be quantified by the angular separation among iRFs across stimulus contexts.

This separation was quantified using circular variance, defined as one minus the length of the mean resultant vector. When all iRFs point in the same direction, they add constructively and the resultant reaches its maximum possible length, giving a circular variance of 0. As the directions become more separated, the vectors increasingly cancel during addition, reducing the resultant and increasing circular variance toward 1. Importantly, the angular separation is captured directly by vector addition; pairwise angles do not need to be calculated explicitly. The resultant length depends on the relative directions of the vectors because vectors pointing in different directions contribute less to the length of their sum than vectors pointing in the same direction.

Circular variance was computed as

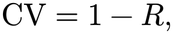

Where

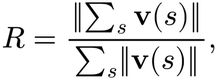

and both sums run over the *S* stimulus contexts. The numerator first adds the iRFs as vectors and then takes the length of the resulting vector. The denominator sums the lengths of the individual iRFs, which is the largest possible length of the resultant and is achieved only when all iRFs point in the same direction. Thus, by the triangle inequality, *R* is bounded between 0 and 1, and CV likewise lies between 0 and 1. *R* can therefore be interpreted as the fraction of total iRF length that remains after vector addition, with larger cancellation indicating greater directional dispersion.

Because the iRF vectors **v** (*s*) are not normalized to unit direction, each vector also reflects the magnitude of its corresponding iRF. Thus, stimulus contexts that produce stronger iRFs contribute more to the measure than those producing weaker iRFs. However, a change in gain alone does not produce context-dependence: if all iRFs remain collinear, regardless of their lengths, the vectors add along the same direction and CV = 0. Circular variance therefore increases specifically as the direction of feature sensitivity changes across stimulus contexts.

### Spatial-extent-matched control: top-*K* pixel analysis

To control for the differences in receptive field extent, for each cell the iRFs were restricted to a fixed number of pixels. Pixels were ranked by how strongly they appear in that cell’s own iRFs: for each stimulus the standard deviation over time of **V** (*c,s*) was taken at every pixel of the extraction window, and the 70th percentile of that quantity across stimuli served as the ranking statistic, so that a pixel strongly engaged by only a subset of stimuli is not diluted by averaging. The top-*K* were retained, with all timepoints kept, and one fixed set of pixel locations was selected per cell and applied identically to every stimulus’s iRF. Flattening these reduced iRFs gives vectors of dimensionality *K* x (retained frames), lower than the *D* used above because the full 15 × 15 (natural scenes) or 8 × 8 (white noise) window is no longer taken. PR and CV were then recomputed from these downsampled iRFs exactly as described above.

### Statistics

PR and CV were compared between cell types using two-sided Mann–Whitney U tests. The null hypothesis was that two cell types are drawn from the same distribution.

## Data availability

The retina electrophysiology data used in this study are available under restricted access as they are part of ongoing investigations. Access can be obtained by contacting the corresponding authors.

## Acknowledgements

We thank Dr. Tirin Moore and Dr. Steven Moriarty for tissue contributions; Jill Desnoyer for experimental support; and our funding sources: Wu Tsai Neurosciences Institute, Research to Prevent Blindness Stein Innovation Award (EJC), NIH NEI R01-EY021271 (EJC), NIH NEI R01-EY029247 (EJC), NEI R01-EY036594 (JZ), Grant # FA9550-26-1-B113 from the Air Force Office of Scientific Research (JZ), an unrestricted grant from Research to Prevent Blindness to the Jules Stein Eye Institute, a CIFAR Fellow Award for Learning in Machines and Brains (JZ), and the Joan and Jerome Snyder Chair in Vision Science at UCLA (JZ).

## Author contributions

All authors contributed to the design of this study. AK and BH performed experiments, collected physiological data, spike sorted and curated the data; SI and BH developed and executed the models; SI, BH and AK developed and executed the analyses; SI prepared the original draft; BH, AK, EJC and JZ reviewed and edited the manuscript; EJC and JZ supervised the study.

