## Supplementary Information for "High-fidelity model of visually-evoked responses reveals differences in multi-feature encoding between major primate retinal ganglion cell types"

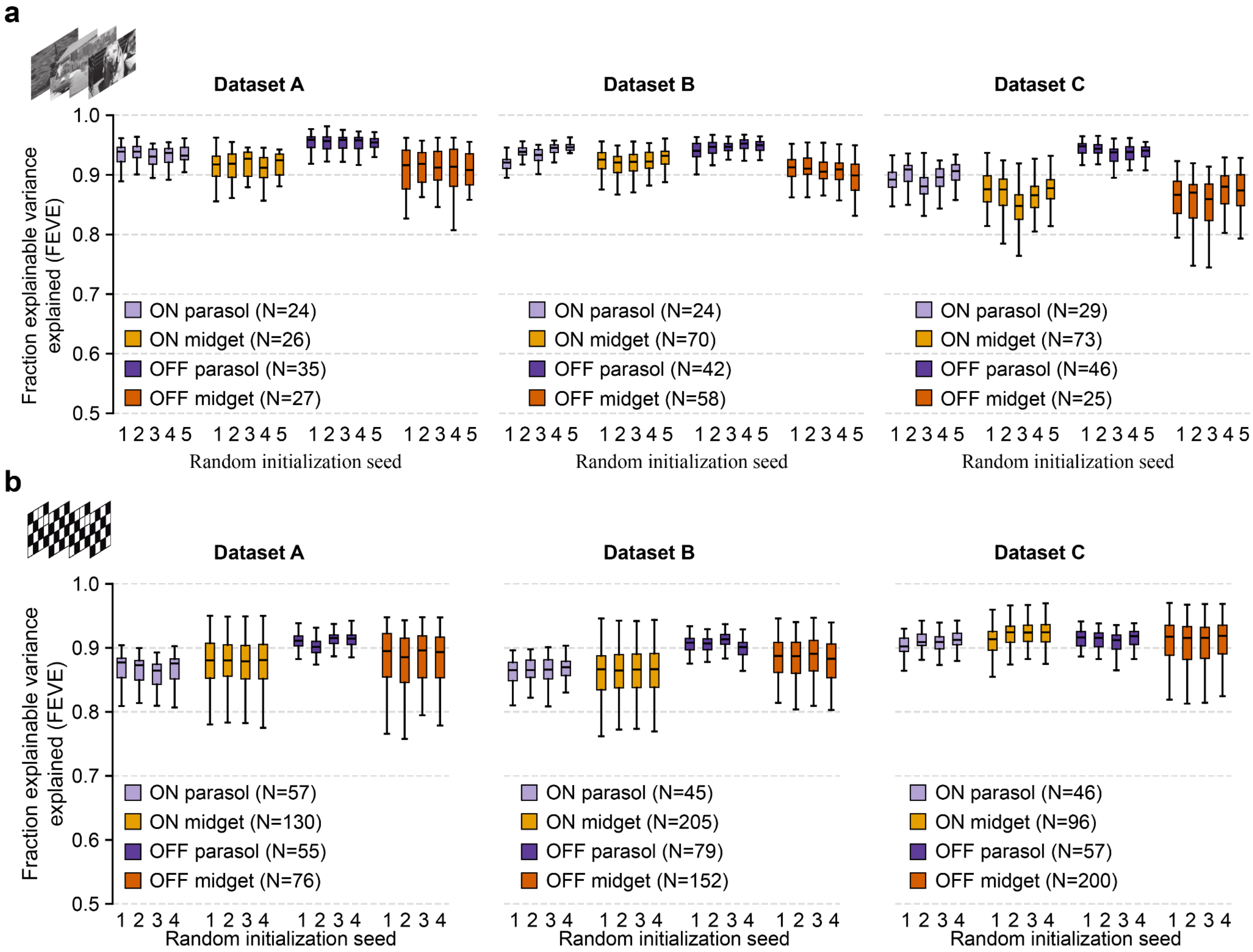


**Supplementary Fig. 1. Model performance is reproducible across random initializations.**

**a**. FEVE for models trained on flashed natural scenes (inset), shown separately for the three datasets. Within each dataset, boxes are grouped by RGC type, and within each group one box shows each random initialization seed (seeds numbered along the x axis; five per dataset). Each seed is a single model trained on all RGCs of that dataset. Boxes, interquartile range (IQR); center lines, medians; whiskers, 1.5 × IQR. Light purple, ON parasol; light orange, ON midget; dark purple, OFF parasol; dark orange, OFF midget. Number of RGCs (N) is shown with each cell-type label.

**b**. As in **a**, for models trained independently on binary checkerboard white noise; four seeds per dataset.

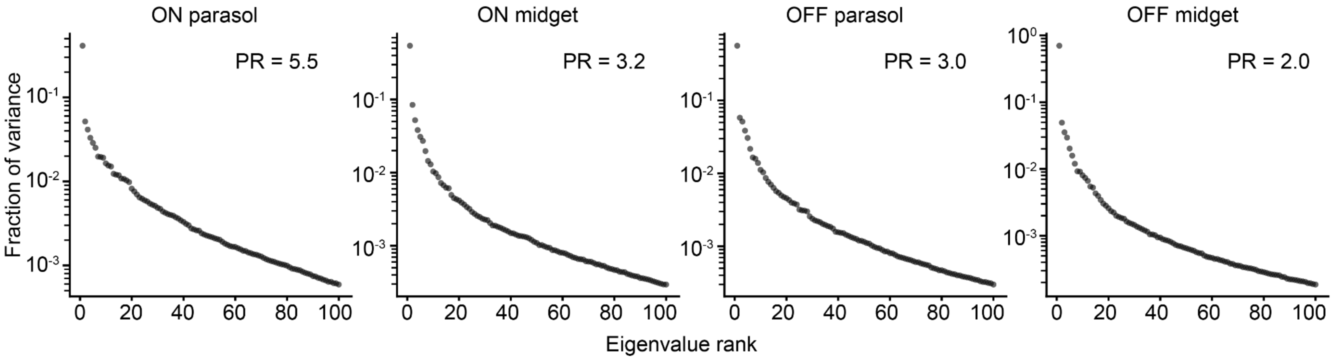


**Supplementary Fig. 2. Eigenvalue spectra of the iRF covariance decay gradually, without a clear cutoff.** Fraction of variance explained by each eigenvalue of the iRF covariance matrix, plotted against eigenvalue rank for one representative RGC of each type from Dataset A, using models trained on flashed natural scenes. For each RGC type, the cell whose PR was closest to the median PR across cells of that type was selected as the exemplar for this figure. Each gray point represents an eigenvalue normalized by the sum of all eigenvalues; the first 100 eigenvalues are shown on a logarithmic y-axis. The PR of the selected RGC is indicated in each panel.

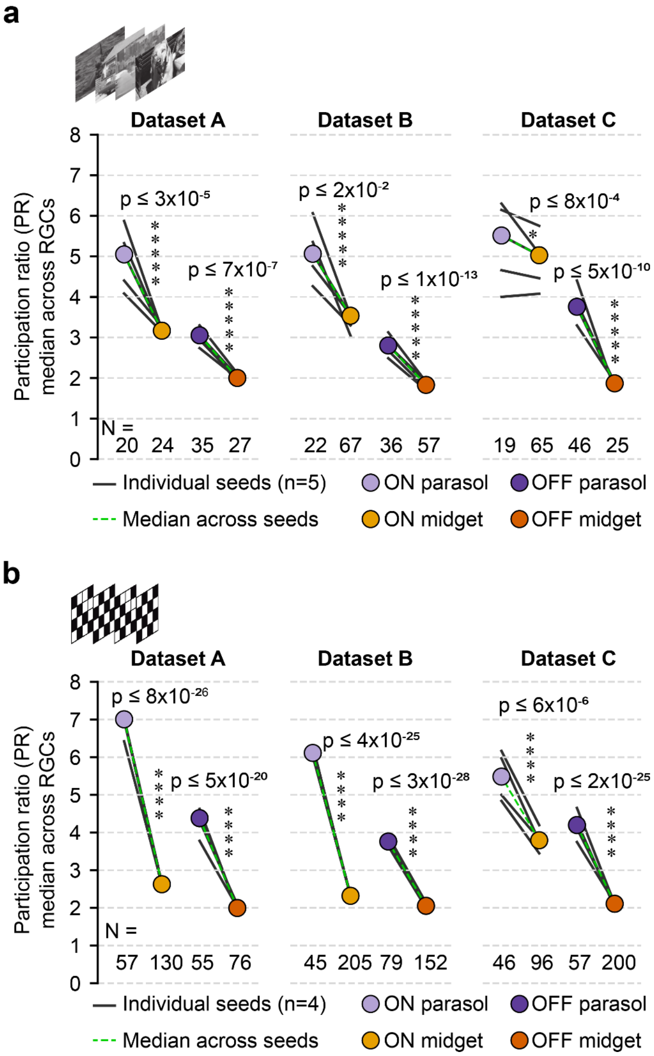


**Supplementary Fig. 3. Greater feature dimensionality in parasol RGCs is robust across random initializations.**

**a.** Median PR across RGCs for each cell type, in models trained on flashed natural scenes from five different random initialization seeds, shown for each of three datasets. Thin gray lines connect parasol and midget median PR from each of five random seeds; dashed green lines and filled circles indicate across-seed medians. Colors: light purple, ON parasol; light orange, ON midget; dark purple, OFF parasol; dark orange, OFF midget. Numbers below each position indicate the RGCs (N) retained for PR and CV analyses (Methods). Asterisks mark seeds with significant parasol–midget differences (two-sided Mann–Whitney U tests on per-RGC PR); the p-value above each column is the largest among significant seeds.

**b.** As in a, for models trained independently on binary checkerboard white noise, using four seeds per dataset.

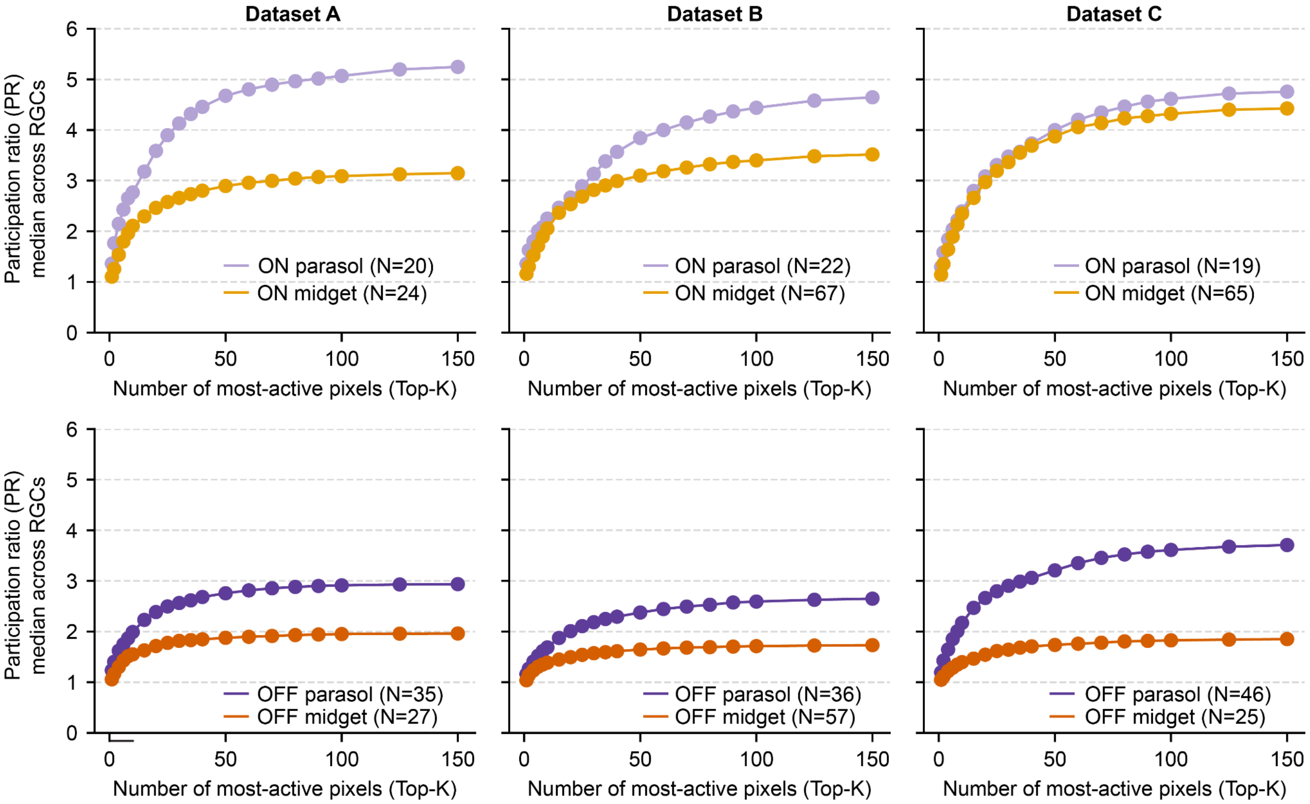


**Supplementary Fig. 4. Feature dimensionality at matched spatial extents between parasol and midget RGCs**

Median PR across RGCs as a function of the number of most-active pixels (top-$K$) retained per RGC, for models trained on flashed natural scenes. For each RGC, PR was recomputed after restricting its iRF to its $K$ most strongly engaged pixels (Methods). Columns show datasets; top and bottom rows show ON and OFF RGCs, respectively. Filled circles indicate median PR at each $K$. Light purple, ON parasol; light orange, ON midget; dark purple, OFF parasol; dark orange, OFF midget. N, the number of RGCs per cell type and across which median PR is computed.

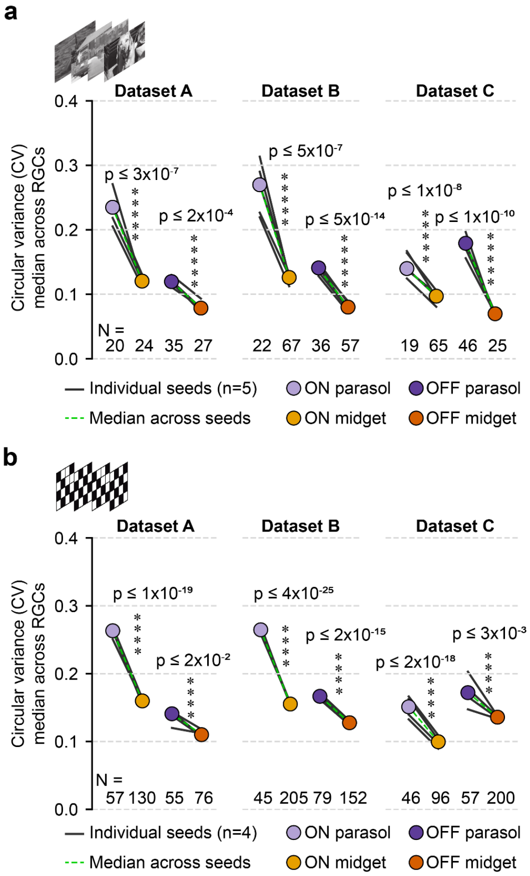


**Supplementary Fig. 5. Greater feature context-dependence in parasol RGCs is robust across random initializations.**

**a**. Median CV across RGCs for each cell type, in models trained on flashed natural scenes from five different random initialization seeds, shown for each of three datasets. Thin gray lines connect parasol and midget median CV from each of five random seeds; dashed green lines and filled circles indicate across-seed medians. Colors: light purple, ON parasol; light orange, ON midget; dark purple, OFF parasol; dark orange, OFF midget. Numbers below each position indicate the RGCs (N) retained for PR and CV analyses (Methods). Asterisks mark seeds with significant parasol–midget differences (two-sided Mann—Whitney U tests on per-RGC CV); the p-value above each column is the largest among significant seeds.

**b**. As in **a**, for models trained independently on binary checkerboard white noise; four seeds per dataset.

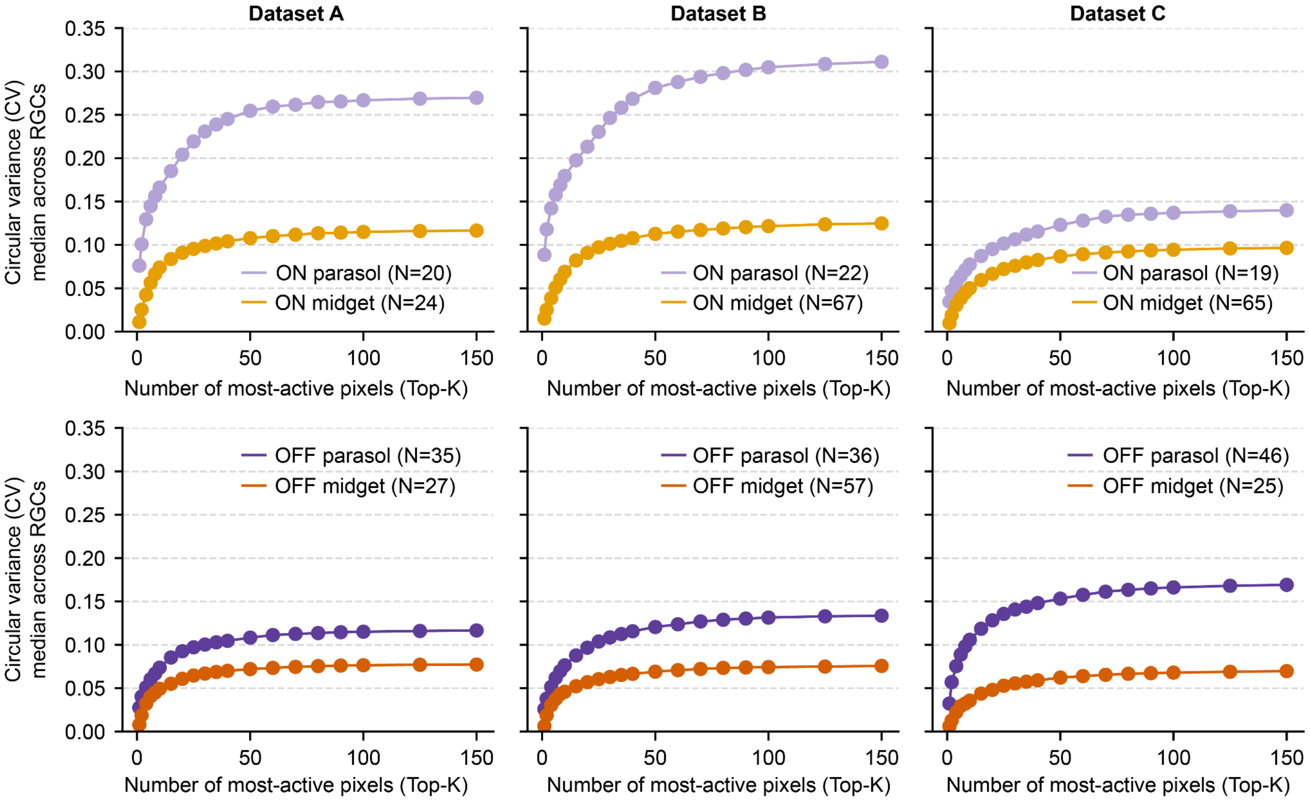


**Supplementary Fig. 6. Feature context-dependence at matched spatial extents.**
Median CV across RGCs as a function of top-$K$, the number of most-active pixels retained per RGC, for models trained on flashed natural scenes. For each RGC, CV was recomputed after restricting its iRF to its $K$ most strongly engaged pixels (Methods). Columns show datasets; top and bottom rows show ON and OFF RGCs, respectively. Filled circles indicate median CV at each $K$. Light purple, ON parasol; light orange, ON midget; dark purple, OFF parasol; dark orange, OFF midget. N, the number of RGCs per cell type and across which median CV is computed.

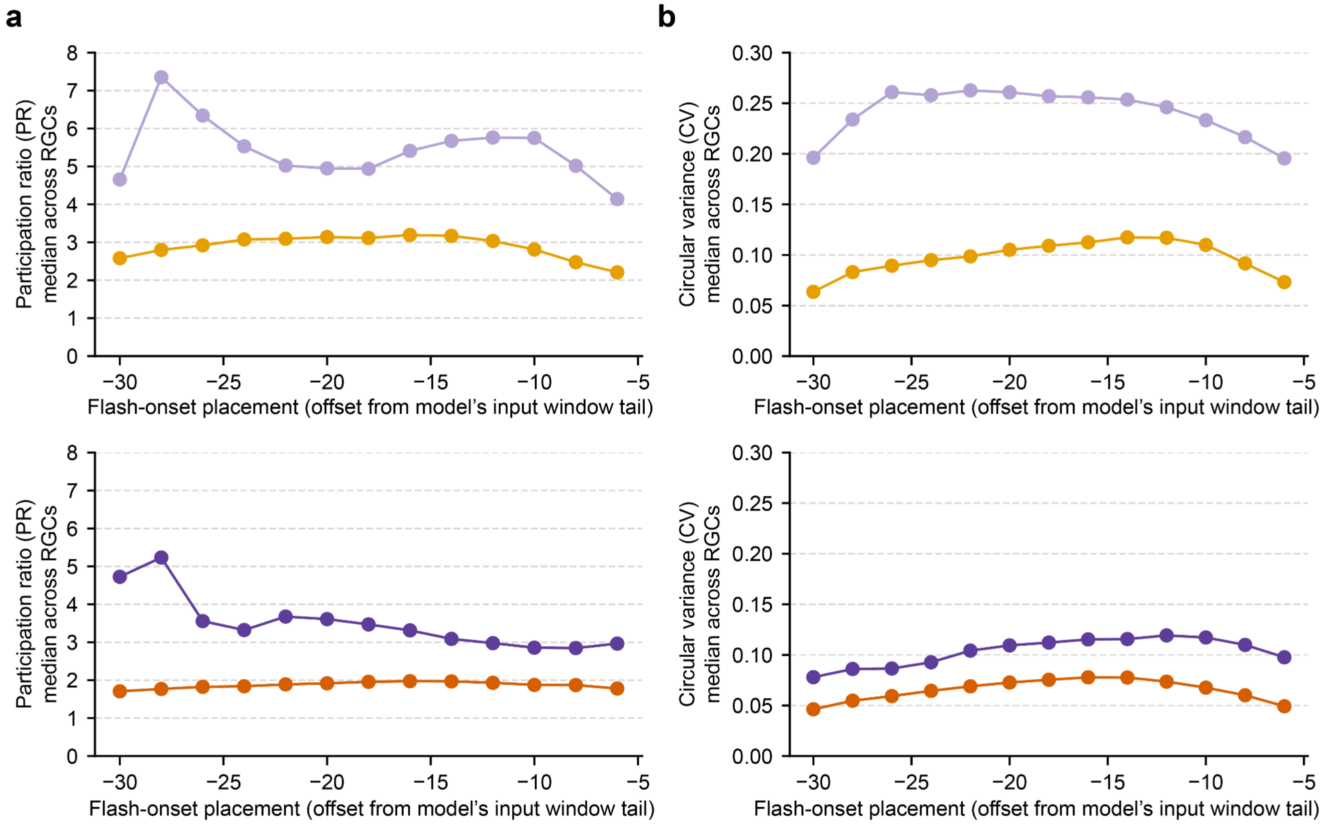


**Supplementary Fig. 7. Robustness of feature dimensionality and context-dependence to flash-onset placement.**
Median PR **(a)** and CV **(b)** across RGCs of Dataset A as a function of the position of flash onset within the model’s temporal input window for flashed natural scenes. For each RGC, iRFs were recomputed at each flash-onset placement, expressed as a frame offset from the end of the input window. Top and bottom rows show ON and OFF RGCs, respectively. Filled circles indicate median PR or CV at each placement. Light purple, ON parasol; light orange, ON midget; dark purple, OFF parasol; dark orange, OFF midget. Although absolute PR and CV values varied with flash-onset placement, parasol RGCs exhibited higher median PR and CV than midget RGCs of the same polarity across all placements tested.
